# Developing Diffusion-Weighted Imaging Metrics as Biomarkers for Tau Pathology in Older Adults

**DOI:** 10.64898/2026.12.10.772903

**Authors:** Adam Kimbler, Julie M. Loritsch, Craig E.L. Stark, the Alzheimer’s Disease Neuroimaging Initiative

**Author notes:** Co-first authors (Adam Kimbler, Julie M. Loritsch). Data used in preparation of this article were obtained from the Alzheimer’s Disease Neuroimaging Initiative (ADNI) database (adni.loni.usc.edu). As such, the investigators within the ADNI contributed to the design and implementation of ADNI and/or provided data but did not participate in analysis or writing of this report. A complete listing of ADNI investigators can be found at: http://adni.loni.usc.edu/wp-content/uploads/how_to_apply/ADNI_Acknowledgement_List.pdf. Corresponding author, 1424 Biological Sciences III Irvine, CA, 92697 USA.

## Abstract

Tau pathology, a key hallmark of Alzheimer’s disease, spreads along a stereotyped anatomical trajectory. While PET imaging is the gold standard for detecting tau, its high cost, radiation exposure, and limited availability highlight the need for scalable, non-invasive alternatives. Diffusion-weighted imaging (DWI) captures microstructural grey matter changes prior to macrostructural atrophy, offering promise for early detection.

We evaluated whether multi-shell cortical diffusion metrics predict tau positivity across 212 subjects from two independent datasets. Diffusion metrics were extracted using DTI, NODDI, and MAP-MRI. Machine learning models were trained to predict tau status, systematically incorporating structural and demographic features.

Single-region logistic regression models yielded moderate performance (AUC $\approx$ 0.70). Feature selection identified perpendicular non-Gaussianity, fractional anisotropy, and axial diffusivity as key diffusion predictors, with the right precuneus achieving an AUC of 0.803. NODDI performed comparatively worse due to violations of its fixed axial diffusivity assumption in tau-positive brains. Integrating cortical thickness markedly enhanced performance, raising AUCs to 0.843 (gradient boosting) and 0.850 (random forest). Voxel-wise support vector machines highlighted the bilateral temporal lobe and precuneus as primary predictive regions, aligning with established Braak staging.

Multimodal MRI combining grey matter microstructure and cortical thickness provides a robust, non-invasive proxy for tau status, offering an accessible screening alternative to PET for early Alzheimer’s disease detection.

**SIGNIFICANCE:** Tau-PET imaging is crucial for diagnosing and monitoring Alzheimer’s disease, but its high cost, radiation risk, and limited accessibility restrict widespread clinical and research use. This study demonstrates that advanced multi-shell diffusion-weighted MRI, combined with cortical thickness metrics, serves as an accurate, non-invasive proxy for tau positivity. Machine learning models combining grey matter microstructural changes with structural measures achieved high predictive accuracy (AUC up to 0.850), mapping key predictive regions to established Braak staging patterns. By capturing early microstructural alterations before overt atrophy occurs, this multimodal MRI approach offers a scalable, safe, and cost-effective alternative to PET, potentially transforming early screening, patient stratification, and longitudinal monitoring in Alzheimer’s disease.

## 1. Introduction

Neurodegenerative diseases like Alzheimer’s disease begin with disruptions in tissue microstructure that often precede cognitive symptoms by years. Diffusion-weighted MRI (DWI) offers a sensitive, non-invasive method for detecting these early microstructural changes in vivo, well before atrophy is visible on structural MRI. By measuring the directional diffusion of water molecules, diffusion allows us to infer features of cellular architecture, such as fiber organization, neurite density, and tissue compartmentalization, making it a promising scalable biomarker platform for early detection and disease monitoring across AD and related dementias (ADRD)(Colgan et al., 2016), as well as conditions like Parkinson’s disease (Mitchell et al., 2019).

The current gold standard for assessing tauopathy and the progression of Alzheimer’s related pathologies is Positron Emission Tomography (Groot et al., 2022), which uses a radioactive tracer (typically Fluorine-18) to image tau deposition across brain regions. This process is costly and constrained by radioactive tracer decay. Plasma-based p-tau217 (Ashton et al., 2024; Bolsewig et al., 2024) provides a less expensive and readily deployed alternative but lacks clarity for assessing regional tau deposition and disease progression overall.

Many advanced diffusion techniques leveraging multi-shell diffusion acquisitions allow for the differentiation of microstructural components of neurons within a voxel. Neurite orientation dispersion and density imaging (NODDI) can provide information on the proportion of neurites (dendrites and axons), cell bodies, or free water within a voxel (H. Zhang et al., 2012). Mean apparent propagator (MAP) MRI represents the q-space in three dimensions via series expansions, allowing examination of complex microstructural features and the Gaussian structure of diffusion across voxels (Özarslan et al., 2013). Prior studies have investigated associations with cortical microstructure and ADRD pathology (Spotorno et al., 2023).

Moreover, previous work from our lab has shown that NODDI metrics derived from gray matter can predict memory performance in older adults beyond DTI and volume metrics alone (Kimbler & Stark, 2025; Radhakrishnan et al., 2020) and MAP-MRI further improves these models.

The current study extends these findings by examining if combinations of diffusion metrics can predict tau positivity in large datasets. We began by using a basic logistic regression model to determine whether diffusion metrics from cortical regions can predict tau status. We optimized these models using gradient boosting and random forest classification models to better support the nonlinear trajectory in predicting tau status. Finally, we used support vector machines (SVM) to determine which regional voxels were most informative for classifying tau status.

## 2. Methods

### 2.1 Demographics

Subject demographics are included in Table 1.

#### 2.1.1 ADNI

Data used in the preparation of this article were obtained from the Alzheimer’s Disease Neuroimaging Initiative (ADNI) database (adni.loni.usc.edu). ADNI was launched in 2003 as a public-private partnership, led by Principal Investigator Michael W. Weiner, MD. The primary goal of ADNI has been to test whether serial magnetic resonance imaging (MRI), positron emission tomography (PET), other biological markers, and clinical and neuropsychological assessment can be combined to measure the progression of mild cognitive impairment (MCI) and early Alzheimer’s disease (AD). The data were accessed and downloaded on January 22nd, 2024. 142 subjects from the ADNI3 and ADNI4 cohorts were included based on availability of multi-shell diffusion data and computed PET metrics.

#### 2.1.2 SCAN

Additional data for this article was obtained from the Standardized Centralized Alzheimer’s & Related Dementias Neuroimaging (SCAN) database (scan.naccdata.org). The goal of SCAN is to enable standardized PET and MRI data collection across the Alzheimer’s Disease Research Centers (ADRC) Program so that it can be combined and shared with researchers around the world via the NACC Data Platform. The data were accessed and downloaded on November 3, 2025. 70 subjects meeting the same inclusion criteria were used.

### 2.2 MR acquisition

#### T1w

Structural images were acquired using a magnetization-prepared rapid gradient echo (MP-RAGE) protocol (echo time (TE)/repetition time (TR) =2.98/2300 ms, 208 axial slices, FOV =240 x 256 mm, GRAPPA acceleration factor =2, and in 1.0 mm isotropic resolution) that resulted in a T1-weighted image.

#### DWI

One multi-shell (13 0 s/mm^2^, 6 500 s/mm^2^, 48 1000 s/mm^2^, and 60 2000 s/mm^2^ shells) sequence was available with the following diffusion parameters: TE/TR =71/3400 ms, FOV =116 × 116 mm, 81 axial slices, acquisition time =10 min and 57 s, multi-band acceleration factor =3 and in 2.0 mm isotropic resolution. The acquisition was acquired on the axial plane with a phase-encoding direction of posterior-anterior.

### 2.3 Anatomical data preprocessing

The T1-weighted (T1w) image was corrected for intensity non-uniformity (INU) using N4BiasFieldCorrection in ANTs 2.3.1^11^ and used as T1w-reference throughout the workflow. The T1w-reference was then skull-stripped using antsBrainExtraction.sh (ANTs 2.3.1), using OASIS as target template. Spatial normalization to the ICBM 152 Nonlinear Asymmetrical template version 2009c (Fonov et al., 2009) was performed through nonlinear registration with antsRegistration (Avants et al., 2008), using brain-extracted versions of both T1w volume and template. Brain tissue segmentation of cerebrospinal fluid (CSF), white-matter (WM), and gray-matter (GM) was performed on the brain-extracted T1w using FAST (Y. Zhang et al., 2001).

Cortical parcellations were derived using FreeSurfer ‘recon-all’ with the Desikan-Killany atlas (Fischl, 2012).

### 2.4 Diffusion data preprocessing

Images were grouped into two phases encoding polarity groups. Any images with a b-value less than 100 s/mm^2^ were treated as a *b*=0 image. MP-PCA denoising as implemented in MRtrix3’s dwidenoise (Veraart et al., 2016) was applied with a 5-voxel window. After MP-PCA, Gibbs unringing was performed using MRtrix3’s mrdegibbs (Kellner et al., 2016). Following unringing, B1 field inhomogeneity was corrected using dwibiascorrect from MRtrix3 with the N4 algorithm (Tustison et al., 2010). After B1 bias correction, the mean intensity of the DWI series was adjusted so all the mean intensity of the b=0 images matched across each separate DWI scanning sequence. Both distortion groups were then merged into a single file, as required for the FSL workflows.

FSL (version 6.0.3:b862cdd5)’s eddy was used for head motion correction and eddy current correction (Andersson & Sotiropoulos, 2016). Eddy was configured with a *q*-space smoothing factor of 10, a total of 5 iterations, and 1000 voxels used to estimate hyperparameters. A linear first level model and a linear second level model were used to characterize eddy current-related spatial distortion. *q*-space coordinates were forcefully assigned to shells. Field offset was attempted to be separated from subject movement. Shells were aligned post-eddy. Eddy’s outlier replacement was run (Andersson et al., 2016). Slice groups were formed for the data, only including values from slices determined to contain at least 250 intracerebral voxels. Groups deviating more than 4 standard deviations from the prediction had their data replaced with imputed values. Data was collected with reversed phase-encode blips, resulting in pairs of images with distortions going in opposite directions. Here, multiple DWI series were acquired with opposite phase encoding directions, so b=0 images were extracted from each. From these pairs, the susceptibility-induced off-resonance field was estimated using a method similar to that described in previous literature (Andersson et al., 2003). The fieldmaps were ultimately incorporated into the eddy current and head motion correction interpolation. Final interpolation was performed using the Jacobian modulation method to account for signal pile-up/dilution caused by local stretching/compression.

Several confounding time-series were calculated based on the preprocessed DWI: framewise displacement (FD) using the implementation in *Nipype* (following standard definitions (Power et al., 2014)). The head-motion estimates calculated in the correction step were also placed within the corresponding confounds file. Slice-wise cross correlation was also calculated. The DWI time-series were resampled to ACPC, generating a preprocessed DWI run in ACPC space with 2 mm isotropic voxels.

Reconstruction was performed using *QSIprep* 0.14.3, which is based on *Nipype* 1.6.1 (K. Gorgolewski et al., 2011; K. J. Gorgolewski et al., 2018). Many internal operations of *QSIprep* use *nilearn* 0.8.1 (Abraham et al., 2014) and *Dipy* (Garyfallidis et al., 2014). For more details of the pipeline, see the section corresponding to workflows in the *QSIprep* documentation. Diffusion orientation distribution functions (ODFs) were reconstructed using generalized q-sampling imaging (GQI)(Yeh et al., 2010) with a ratio of mean diffusion distance of 1.25. Three diffusion tensor imaging (DTI) values were computed from this fitting that were used in subsequent analyses: axial diffusivity (AD), generalized fractional anisotropy (FA), and radial diffusivity (RD).

#### 2.4.1 NODDI reconstruction

The NODDI model (H. Zhang et al., 2012) was fitted using the AMICO implementation (Daducci et al., 2015). A parallel diffusivity value of 1.3 µm^2^/ms and an isotropic diffusivity value of 3.0 µm^2^/ms were used. The parallel diffusivity value was chosen based on previous work finding differences in parallel diffusivity between gray and white matter^28^. This model fit was then used to compute three outcome metrics: orientation dispersion index (ODI), neurite density index (NDI), and free-water fraction (FWF).

#### 2.4.2 MAP-MRI reconstruction

The MAP-MRI model (Özarslan et al., 2013) was fitted using the DIPY (Garyfallidis et al., 2014) implementation using default values. Default values of DIPY were used, with the following parameters being set: Radial Order =6, Laplacian Regularization =True, Laplacian Weighting =0.2, Positivity Constraint =True, Global Constraints =False, pos grid =15, pos radius =adaptive, Anisotropic Scaling =True, Eigenvalue Threshold =0.0001, bval threshold =infinite, dti scale estimation =True, static diffusivity =0.0007, cvxpy solver =None). Four MAP-MRI metrics were used due to their relative independence of correlation: mean square diffusivity (MSD), q-space inverse variance (QIV), return-to-origin probability (RTOP), and non-Gaussianity (NG).

### 2.5 PET Processing

For ADNI participants, tau PET ([¹⁸F]flortaucipir; AV-1451) SUVR values were normalized to the whole cerebellum (70–90 min post-injection). For SCAN participants, data were processed through the centralized UC Berkeley/Washington University harmonization pipeline with SUVR normalized to inferior cerebellar gray matter (75–115 min post-injection) to minimize off-target binding and optimize sensitivity for tau differences. Data were harmonized across sites using standardized reconstruction protocols.

For both groups, tau positivity was determined using a Gaussian mixture model applied to a Meta Temporal ROI (averaged bilateral entorhinal cortex and amygdala) in all ADNI and SCAN participants with available tau PET, regardless of whether DWI data was also available. This threshold was reduced by 0.5 standard deviations to account for measurement noise (SUVR =1.315).

### 2.6 Statistical Analysis

All analyses were performed in Python. Logistic regressions using L2 penalties (ridge) with different combinations of DWI metrics were conducted using *scikit-learn* (Pedregosa et al., 2011) to predict tau positivity status. Machine learning classifiers (gradient boosting, logistic regression, random forest) were trained on the top 20 ElasticNet-selected features, five-fold cross-validated, and bootstrapped 1000 times for 95% confidence intervals. Models were assessed with diffusion metrics alone, then augmented with demographics (age, sex, education) and structural MRI (volume, cortical thickness). Performance was assessed using accuracy, sensitivity, specificity, and AUC. Finally, the ADNI subset was used in a voxel-wise linear support vector machine using *nilearn* to identify regional diffusion predictors of tau positivity.

## 3. Results

### 3.1 Combinations of cortical diffusion metrics can predict tau status, with the set of metrics with the best fit varying across each region

To examine which regions and metrics predict tau status in older adults with the most straightforward approach, we performed multiple logistic regressions per region (one for each set of predictors; AD, RD, FA, ODI, NDI, FWF, MSD, QIV, RTOP, NG, then combinations of all DTI, NODDI, and MAP-MRI metrics), then chose the predictor set with the highest AUC to represent the region. These predictors were chosen to reduce the maximum number of parameters present across all models, similar to our previous work examining diffusion metrics predicting memory performance (Kimbler & Stark, 2025). We found that most cortical FreeSurfer ROIs could predict tau status with an AUC >0.7 (Fig 1A). A combination of DTI+NODDI metrics from the left hemisphere precentral gyrus was the best predictor with an AUC of 0.730. The top ten region/predictor combinations are displayed in Figure 1B.

**Figure 1.**
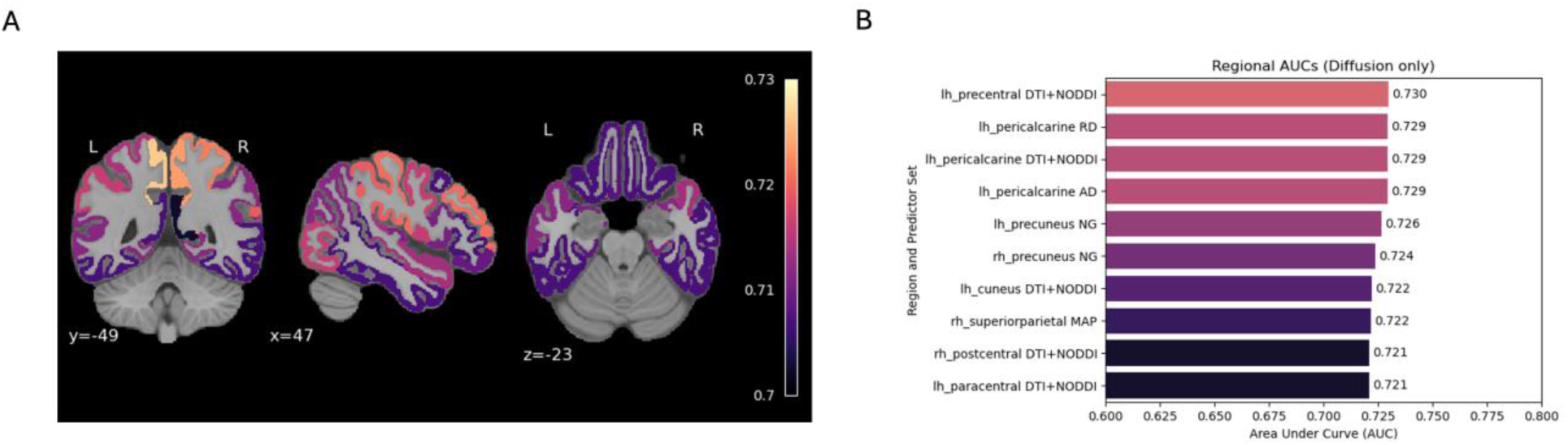
A) Within the combined ADNI+SCAN dataset, all cortical gray matter regions appear to predict tau status with some combination of diffusion metrics, (B) with the highest predictor being the left hemisphere precentral gyrus DTI+NODDI combination leading with an AUC of 0.73. Of note, the left and right precuneus appear to have a relatively high AUC of 0.726 and 0.724 respectively.

### 3.2 The addition of cortical thickness improves prediction of tau status when used in conjunction with diffusion metrics

To examine whether structural MRI metrics and demographic data could strengthen diffusion-based tau status predictions, we re-ran initial analyses adding cortical thickness as calculated by FreeSurfer. Adding cortical thickness improved overall model fit somewhat, with the maximum AUC rising from 0.73 to 0.764 (with a combination of NODDI, MAP-MRI and cortical thickness from the right hemisphere precuneus being the strongest predictor) (Fig 2A). The inclusion of age, sex, and education in the model did not change the overall order of predictor sets but instead reduced the model fit model, likely due to the L2 penalty of the ridge regression models (Fig 2B).

**Figure 2.**
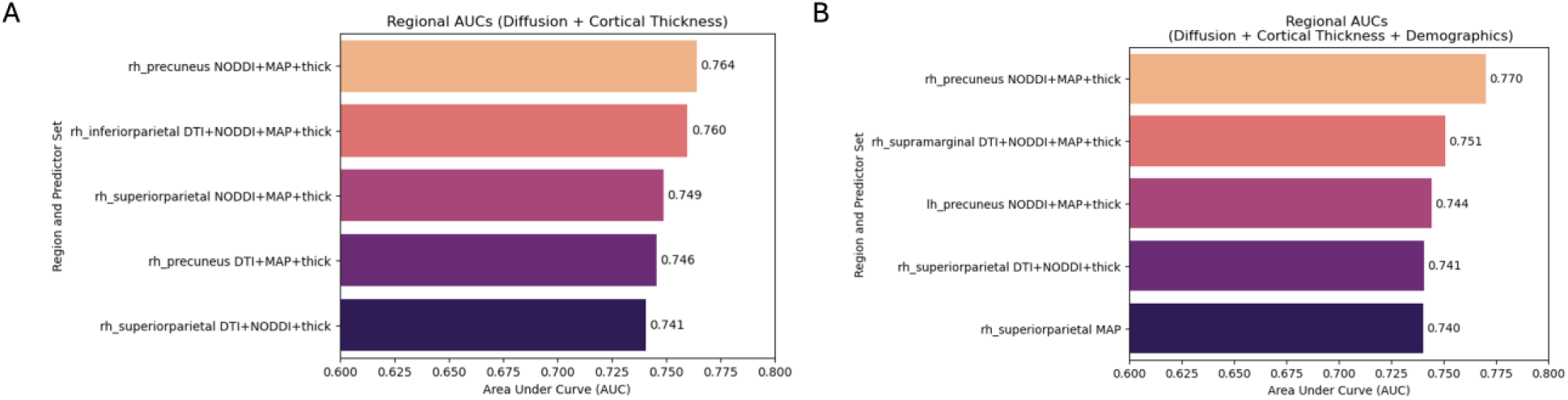
A) When adding cortical thickness to each of the models, the right hemisphere precuneus jumps to the lead with an AUC of 0.764 when using a combination of NODDI+MAP+cortical thickness. B) The addition of demographic information further pushes the AUC higher to 0.770, but reduces most other AUC values, but notably left precuneus rejoins the top five combinations.

### 3.3 Permutation analysis reveals that models containing perpendicular NG, AD, and/or FA provide higher model AUCs than all other models

To move away from this approach of testing either single metrics or models with all metrics that rely on L2 penalization for feature selection, we next evaluated a permutation-based approach. With this approach, each region receives all possible permutations of six predictors from its individual structural and diffusion predictors (AD, RD, FA, ODI, NDI, FWF, MSD, QIV, RTOP, RTAP, RTPP, NG, NG perpendicular, NG parallel, volume, cortical thickness). After all permutations were calculated, we found that overall AUCs improved from previous models, with the right precuneus reaching an AUC of 0.803 across three different sets of permutations and making up the majority of the top ten sets (Fig 3A). Following this, we organized each model based on which predictor contributed the most to the model (i.e., had the highest absolute coefficient in the logistic regression model). Notably, across all regions, models containing perpendicular NG performed exceptionally well. Averaging across all regions (Fig 3B), we can see that models containing NG had the highest AUCs on average (0.699), followed by FA (0.676) and AD (0.673). See Supplementary Figure 1 for a regional breakdown.

**Figure 3.**
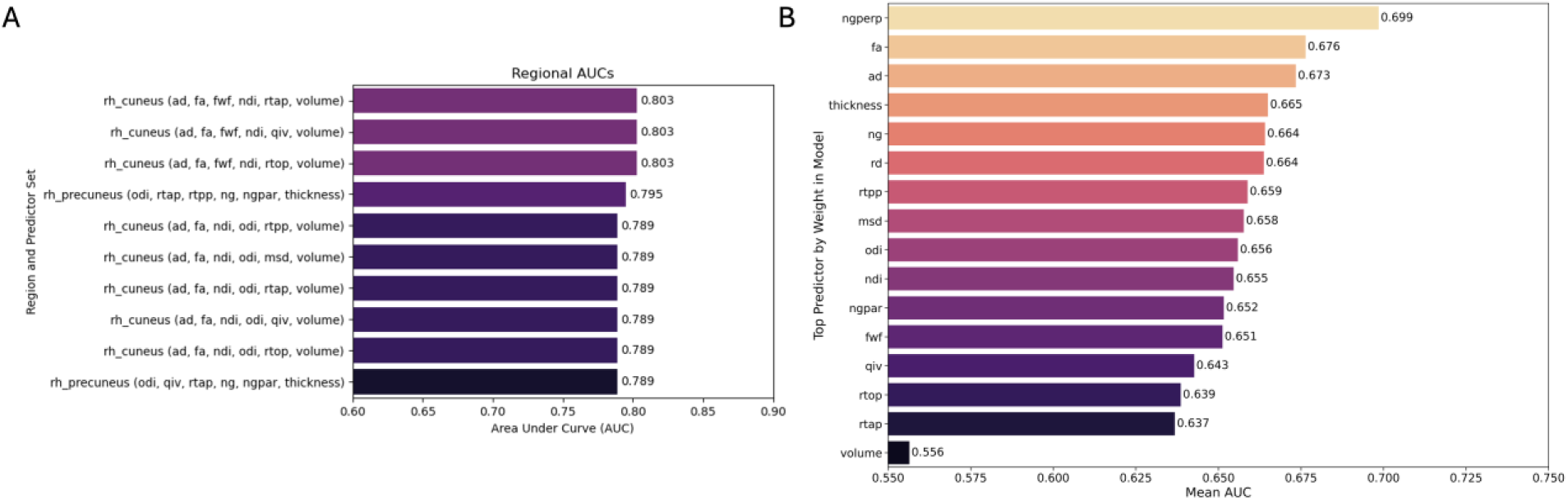
A) After conducting all possible permutations of six structural and diffusion predictors, we found that overall AUCs improved from previous models, with the right precuneus reaching an AUC of .803 across three different sets of permutations and making up the majority of the top 10 sets. We then calculated the average AUC across regions for each max predictor. B) We found that across all regions, models containing perpendicular NG had the highest AUCs on average (0.699), followed by FA (0.676), then AD (0.673).

### 3.4 Nonlinear classification models improve tau status predictions

As the relationship between diffusion and tau status may not be simple, we next incorporated the above findings into alternative machine learning classification models to see whether predictive performance could be further improved via non-linear models. Gradient boosting, random forest, and logistic regression classifiers were trained using the top 20 diffusion metrics selected by the largest ElasticNet coefficients (Supplementary Table 1) and were five-fold cross-validated and bootstrapped 1000 times for 95% confidence intervals. The non-linear models outperformed logistic regression, with AUCs of 0.746 [0.665, 0.829] and 0.760 [0.684, 0.837] for gradient boosting and random forest respectively, compared to 0.704 [0.610, 0.792] for logistic regression (Fig 4A). As with the simpler models, adding demographics (subject age, sex, education) had minimal impact on model performance (Fig 4B). However, adding structural MRI measures of volume and cortical thickness improved classification, increasing AUC by approximately 0.09 for nonlinear models and by approximately 0.03 for logistic regression (Fig 4C), yielding final AUCs of 0.843 [0.772, 0.908] and 0.850 [0.789, 0.904] for gradient boosting and random forest respectively.

**Figure 4.**
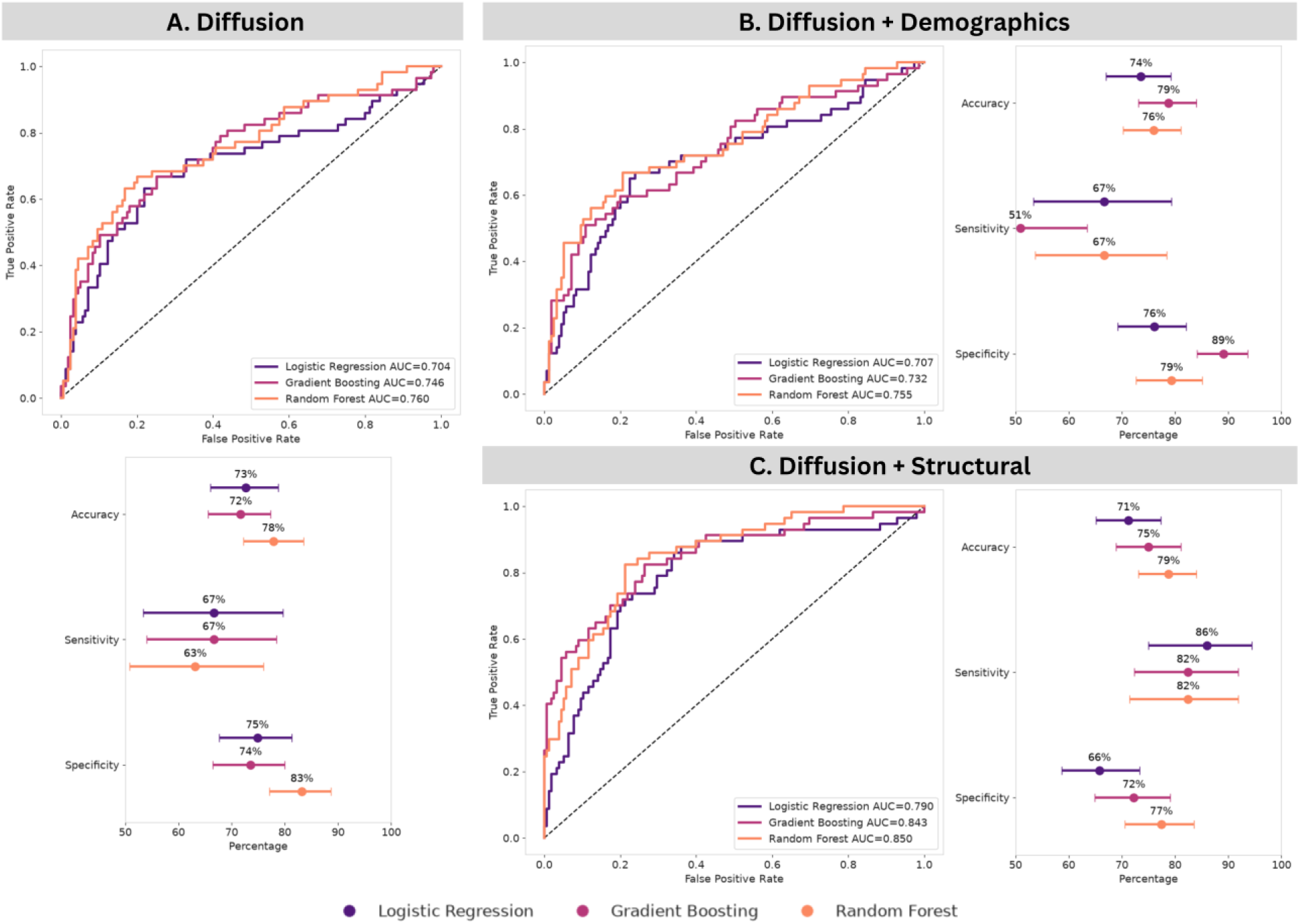
A) 20 diffusion metrics were input into three machine learning classifiers: gradient boosting, logistic regression, and random forest. AUC, accuracy, sensitivity, and specificity are shown, with the nonlinear models performing the best (AUCs = 0.746 and 0.760 respectively). B) When adding demographics of subject age, sex, and education, there were no significant improvements to model performance. C) When adding structural measures of volume and cortical thickness, model performance improved to 0.843 and 0.850 for the non-linear gradient boosting and random forest and 0.793 for logistic regression.

### 3.5 Voxel-wise diffusion prediction of tau positivity status highlight regions consistent with tau spread pattern

Finally, while our prior analyses were focused largely on how well diffusion could predict tau status, irrespective of region, a key question is whether diffusion’s predictive value has face validity for biological plausibility by following the known pattern of tau deposition. ROI-based approaches can do so (e.g., Fig 1A) but are driven by the atlas used to define the ROIs which may or may not aggregate the appropriate voxels for a given question. We therefore utilized a voxel-wise machine learning framework to identify regions where the combined diffusion signal was most informative for predicting tau positivity.

While the gradient boosting and random forest models provided better classification than logistic regression, these models are less suitable for voxel-wise analysis as they produce feature importance estimates that are difficult to aggregate across thousands of highly correlated voxels. Rather, we used a support vector machine (SVM), a method commonly used for high-dimensional neuroimaging data that allows for interpretable voxel-wise statistical maps through its decision scores.

Subject-level diffusion maps (AD, FA, NDI, FWF, NGPERP, QIV) were registered to MNI space with a 50% probability gray matter map applied. A polynomial-kernel SVM was trained using stratified five-fold cross-validation. In each fold, the model was trained on one subset and evaluated on the held-out test subset from which the decision scores were extracted. Voxel-wise Pearson correlations were computed between signal intensity of each voxel and the SVM decision scores to yield a combined correlation map for each fold. These maps were then aggregated across folds using a Fisher r-to-z transformation. The final output consisted of a voxel-wise statistical map representing the association between combined diffusion signal and predicted tau status, where a larger absolute z-score indicates voxels that contributed more strongly to a tau status decision. A cluster size threshold of 61 voxels (488 mm^3^) was established via 1000 permutations. Voxels were thresholded at |z| >1.96 (p <0.05) and |z| >2.58 (p <0.01) for visualization.

We found that primarily temporal voxels supported a tau positivity status prediction and survived initial thresholding (|z| >1.96, p <0.05). Tau positivity status was primarily associated with changes in diffusion metrics in the temporal lobe, suggesting a change in microstructural integrity synonymous with tau accumulation (Fig 5A). Significant clusters were observed in the bilateral temporal pole, entorhinal cortex, middle and inferior temporal gyri, rostral anterior cingulate cortex, and lateral orbitofrontal cortex (|z| >1.96, p <0.05), with clusters restricted to the anterior cingulate, entorhinal, and middle temporal cortex at a stricter threshold (|z| >2.58, p <0.01; Supplementary Fig 2A). These results are consistent with the known spatial distribution of tau pathology, with the entorhinal cortex among the earliest sites of accumulation before spread through the medial temporal lobe. Frontal and cingulate clusters may reflect involvement of higher-order regions connected to the temporal lobe during later disease stages.

**Figure 5.**
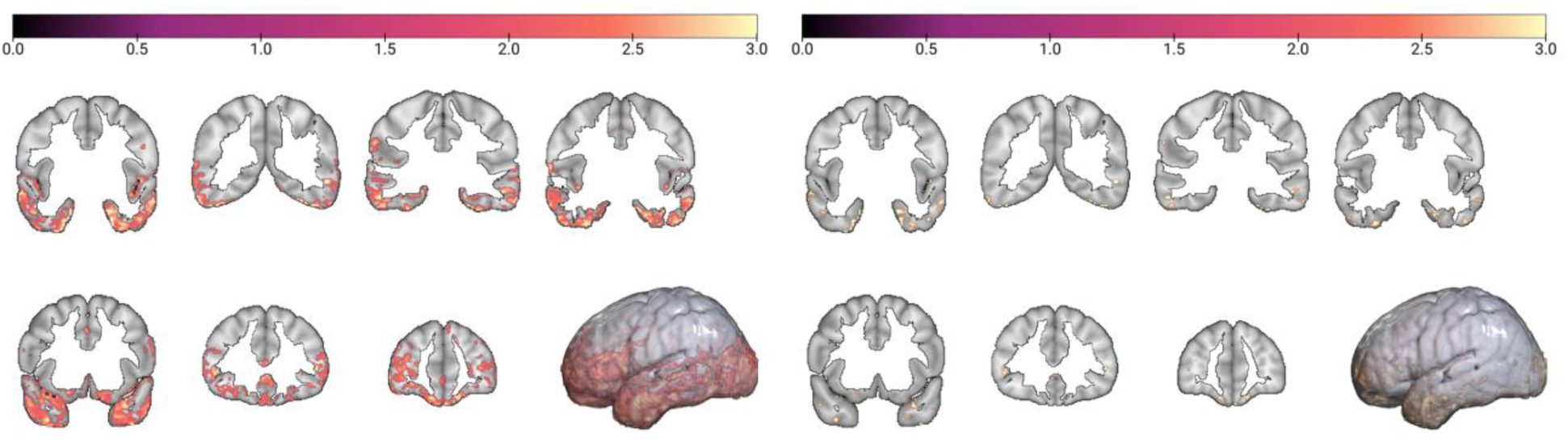
A) Voxel-wise prediction of tau positivity highlighted regions in the temporal lobe, consistent with Braak stage progression. Color bar corresponds to z-score, where a higher absolute value of a z-score means the voxel contributed more to the tau positivity status decision; voxels restricted to clusters larger than 61 voxels and values of |z| > 1.96. B) When restricting the voxel-wise framework to only amyloid beta positive individuals, signal increased in the temporal lobe, as well as in the precuneus and posterior cingulate region.

Moreover, when restricting the model to only amyloid-positive subjects, overall model reliability increased (Fig 5B). In addition to matching results from all subjects, predictive clusters emerged in the inferior temporal cortex, insula, posterior cingulate cortex, and precuneus (|z| >1.96, p <0.05); a stricter significance threshold restricted results to the precuneus, posterior cingulate, inferior and middle temporal, and entorhinal cortex (|z| >2.58, p <0.01; Supplementary Fig 2B). These regions align with early amyloid deposition, suggesting amyloid may contribute to tau propagation through cortical networks. Additionally, the involvement of the precuneus matches our ROI-based analyses, providing consistent evidence that this region may have microstructural differences associated with tau positivity.

## 4. Discussion

We investigated whether gray matter diffusion metrics could predict tau positivity status. Across logistic regression, permutation analysis, and nonlinear classifiers, cortical diffusion metrics demonstrated consistent moderate predictive performance. Structural measures, particularly cortical thickness, improved predictions across all model types, with nonlinear models achieving AUCs >0.84. Voxel-wise SVM analyses identified the temporal lobe and precuneus as most informative, closely mirroring regional analyses.

While tau accumulation is associated with progression throughout the temporal lobe, the precuneus also emerged as a consistently important region across multiple analyses (Fig 3; Fig 5B). Previous studies have reported elevated tau PET SUVR in both temporal and precuneus/parietal regions in symptomatic ADRD (Gordon et al., 2019) and associations between Braak stage III–IV tau and amyloid accumulation in the precuneus. Moreover, the precuneus is among the earliest regions to show hypoperfusion during Alzheimer’s progression (Miners et al., 2015). Together, these findings suggest the diffusion signal in the precuneus may reflect the combined effects of vascular dysfunction, amyloid, and tau pathology rather than tau alone. Additional multimodal studies would be needed to determine the contributions of different pathological changes.

Perpendicular non-Gaussianity, or the normality of diffusion of water along the radial plane, was among the most consistently strong predictors. This suggests that diffusion along that plane is strongly disrupted in tau related pathology within our sample. Similarly, fractional anisotropy was a strong predictor as well. Taken together, these suggest that tau pathology impacts the structure of cells within the voxels of these given regions either through biasing diffusion due to the mere presence of tau tangles, or though cell body death within the regions. Notably, NODDI metrics were largely absent from top-performing models, despite prior work from our lab demonstrating their utility for predicting cognitive performance (Kimbler & Stark, 2025; Radhakrishnan et al., 2020). One potential explanation for this is the differences in axial diffusivity across these brains. NODDI models rely heavily on a default biological assumption of axial diffusivity, and deviations from these values can impact estimates greatly (Farrher et al., 2025; Guerrero et al., 2019). Axial diffusivity is within the top three strongest predictors by average AUC, indicating that ADRD likely differs strongly across tau status, and potentially differs in normality as indicated by differences in Gaussianity within the regions, suggesting traditional NODDI models may have issues under such conditions.

Several limitations should be noted. First, early models did not account for amyloid beta positivity due to potential collinearities with diffusion metrics. A second limitation is the requirement for subjects to have multi-shell diffusion data to compute NODDI metrics, which significantly impacts the sample size. This constraint will be lessened as multi-shell diffusion data becomes more widely available. Another limitation is from the atlas used. While the FreeSurfer implementation of the Desikan-Killiany atlas is commonly used, the ROI size limits the granularity of analyses, potentially obscuring subregion effects. We attempt to resolve this with a voxel-wise analysis, but future research may wish to use a more granular atlas with more parcels.

This study provides a promising step toward predicting tau positivity using gray matter DWI. Diffusion has the potential to provide a more accessible approach for identifying individuals who may be tau positive, potentially reducing reliance on tau PET imaging in clinical screenings. The consistent benefit of structural MRI alongside diffusion suggests that multimodal imaging provides the strongest predictions. Incorporating cognitive measures sensitive to early hippocampal dysfunction may further improve prediction, given prior evidence that diffusion is sensitive to microstructural changes associated with cognitive performance (Kimbler & Stark, 2025; Radhakrishnan et al., 2020). Beyond binary classification, future studies could also examine whether diffusion metrics predict continuous tau PET SUVR values. Estimating regional tau burden could provide greater sensitivity to disease stage and regional progression while offering an initial screening step, a chance to monitor treatments, or a more scalable alternative to tau PET imaging.

## 7. Acknowledgements

Data collection and sharing for the Alzheimer’s Disease Neuroimaging Initiative (ADNI) is funded by the National Institute on Aging (National Institutes of Health Grant U19 AG024904). The grantee organization is the Northern California Institute for Research and Education. In the past, ADNI has also received funding from the National Institute of Biomedical Imaging and Bioengineering, the Canadian Institutes of Health Research, and private sector contributions through the Foundation for the National Institutes of Health (FNIH) including generous contributions from the following: AbbVie, Alzheimer’s Association; Alzheimer’s Drug Discovery Foundation; Araclon Biotech; BioClinica, Inc.; Biogen; Bristol-Myers Squibb Company; CereSpir, Inc.; Cogstate; Eisai Inc.; Elan Pharmaceuticals, Inc.; Eli Lilly and Company; EuroImmun; F. Hoffmann-La Roche Ltd and its affiliated company Genentech, Inc.; Fujirebio; GE Healthcare; IXICO Ltd.; Janssen Alzheimer Immunotherapy Research & Development, LLC.; Johnson & Johnson Pharmaceutical Research &Development LLC.; Lumosity; Lundbeck; Merck & Co., Inc.; Meso Scale Diagnostics, LLC.; NeuroRx Research; Neurotrack Technologies; Novartis Pharmaceuticals Corporation; Pfizer Inc.; Piramal Imaging; Servier; Takeda Pharmaceutical Company; and Transition Therapeutics.

The NACC database is funded by NIA/NIH Grant U24 AG072122. SCAN is a multi-institutional project that was funded as a U24 grant (AG067418) by the National Institute on Aging in May 2020. Data collected by SCAN and shared by NACC are contributed by the NIA-funded ADRCs as follows:

Arizona Alzheimer’s Center - P30 AG072980 (PI: Eric Reiman, MD); R01 AG069453 (PI: Eric Reiman (contact), MD); P30 AG019610 (PI: Eric Reiman, MD); and the State of Arizona which provided additional funding supporting our center; Boston University - P30 AG013846 (PI Neil Kowall MD); Cleveland ADRC - P30 AG062428 (James Leverenz, MD); Cleveland Clinic, Las Vegas – P20AG068053; Columbia - P50 AG008702 (PI Scott Small MD); Duke/UNC ADRC – P30 AG072958; Emory University - P30AG066511 (PI Levey Allan, MD, PhD); Indiana University - R01 AG19771 (PI Andrew Saykin, PsyD); P30 AG10133 (PI Andrew Saykin, PsyD); P30 AG072976 (PI Andrew Saykin, PsyD); R01 AG061788 (PI Shannon Risacher, PhD); R01 AG053993 (PI Yu-Chien Wu, MD, PhD); U01 AG057195 (PI Liana Apostolova, MD); U19 AG063911 (PI Bradley Boeve, MD); and the Indiana University Department of Radiology and Imaging Sciences; Johns Hopkins - P30 AG066507 (PI Marilyn Albert, Phd.); Mayo Clinic - P50 AG016574 (PI Ronald Petersen MD PhD); Mount Sinai - P30 AG066514 (PI Mary Sano, PhD); R01 AG054110 (PI Trey Hedden, PhD); R01 AG053509 (PI Trey Hedden, PhD); New York University - P30AG066512-01S2 (PI Thomas Wisniewski, MD); R01AG056031 (PI Ricardo Osorio, MD); R01AG056531 (PIs Ricardo Osorio, MD; Girardin Jean-Louis, PhD); Northwestern University - P30 AG013854 (PI Robert Vassar PhD); R01 AG045571 (PI Emily Rogalski, PhD); R56 AG045571, (PI Emily Rogalski, PhD); R01 AG067781, (PI Emily Rogalski, PhD); U19 AG073153, (PI Emily Rogalski, PhD); R01 DC008552, (M.-Marsel Mesulam, MD); R01 AG077444, (PIs M.-Marsel Mesulam, MD, Emily Rogalski, PhD); R01 NS075075 (PI Emily Rogalski, PhD); R01 AG056258 (PI Emily Rogalski, PhD); Oregon Health and Science University - P30 AG066518 (PIs Lisa Silbert, MD, Kevin Duff, PhD); R56 AG074321 (PI Jeffrey Kaye, MD); Rush University - P30 AG010161 (PI David Bennett MD); Stanford – P30AG066515; P50 AG047366 (PI Victor Henderson MD MS); University of Alabama, Birmingham – P20; University of California, Davis - P30 AG10129 (PI Charles DeCarli, MD); P30 AG072972 (PI Charles DeCarli, MD); University of California, Irvine - P50 AG016573 (PI Frank LaFerla PhD); University of California, San Diego - P30AG062429 (PI James Brewer, MD, PhD); University of California, San Francisco - P30 AG062422 (Rabinovici, Gil D., MD); University of Kansas - P30 AG035982 (Russell Swerdlow, MD); University of Kentucky - P30 AG028283-15S1 (PIs Linda Van Eldik, PhD and Brian Gold, PhD); University of Michigan ADRC - P30AG053760 (PI Henry Paulson, MD, PhD) P30AG0729 31 (PI Henry Paulson, MD, PhD) Cure Alzheimer’s Fund 200775 - (PI Henry Paulson, MD, PhD) U19 NS120384 (PI Charles DeCarli, MD, University of Michigan Site PI Henry Paulson, MD, PhD) R01 AG068338 (MPI Bruno Giordani, PhD, Carol Persad, PhD, Yi Murphey, PhD) S10OD026738-01 (PI Douglas Noll, PhD) R01 AG058724 (PI Benjamin Hampstead, PhD) R35 AG072262 (PI Benjamin Hampstead, PhD) W81XWH2110743 (PI Benjamin Hampstead, PhD) R01 AG073235 (PI Nancy Chiaravalloti, University of Michigan Site PI Benjamin Hampstead, PhD) 1I01RX001534 (PI Benjamin Hampstead, PhD) 1I01RX001381 (PI Benjamin Hampstead, PhD); University of New Mexico - P20 AG068077 (Gary Rosenberg, MD); University of Pennsylvania - State of PA project 2019NF4100087335 (PI David Wolk, MD); Rooney Family Research Fund (PI David Wolk, MD); R01 AG055005 (PI David Wolk, MD); University of Pittsburgh - P50 AG005133 (PI Oscar Lopez MD); University of Southern California - P50 AG005142 (PI Helena Chui MD); University of Washington - P50 AG005136 (PI Thomas Grabowski MD); University of Wisconsin - P50 AG033514 (PI Sanjay Asthana MD FRCP); Vanderbilt University – P20 AG068082; Wake Forest - P30AG072947 (PI Suzanne Craft, PhD); Washington University, St. Louis - P01 AG03991 (PI John Morris MD); P01 AG026276 (PI John Morris MD); P20 MH071616 (PI Dan Marcus); P30 AG066444 (PI John Morris MD); P30 NS098577 (PI Dan Marcus); R01 AG021910 (PI Randy Buckner); R01 AG043434 (PI Catherine Roe); R01 EB009352 (PI Dan Marcus); UL1 TR000448 (PI Brad Evanoff); U24 RR021382 (PI Bruce Rosen); Avid Radiopharmaceuticals / Eli Lilly; Yale - P50 AG047270 (PI Stephen Strittmatter MD PhD); R01AG052560 (MPI: Christopher van Dyck, MD; Richard Carson, PhD); R01AG062276 (PI: Christopher van Dyck, MD); 1Florida - P30AG066506-03 (PI Glenn Smith, PhD); P50 AG047266 (PI Todd Golde MD PhD)

## 10. Consent Statement

All human subjects provided informed consent.

