## supplemental_data for "Developing Diffusion-Weighted Imaging Metrics as Biomarkers for Tau Pathology in Older Adults"

Supplemental Table 1: ElasticNet top diffusion features used in machine learning models

| Region | Diffusion Metric | ElasticNet Coefficient |
| --- | --- | --- |
| rh_superiorparietal | FA | 0.147347 |
| lh_posteriorcingulate | QIV | 0.137722 |
| rh_supramarginal | FA | 0.133603 |
| rh_rostralmiddlefrontal | QIV | 0.132583 |
| Right_Pallidum | AD | 0.131203 |
| rh_frontalpole | NGPERP | 0.127290 |
| rh_rostralmiddlefrontal | FA | 0.126509 |
| rh_inferiortemporal | FA | 0.125849 |
| Left_Thalamus | QIV | 0.125798 |
| rh_parsorbitalis | FA | 0.121206 |
| rh_rostralmiddlefrontal | AD | 0.119111 |
| Right_Putamen | QIV | 0.117284 |
| rh_lateralorbitofrontal | QIV | 0.115201 |
| lh_superiortemporal | AD | 0.112582 |
| lh_medialorbitofrontal | AD | 0.111737 |
| rh_precentral | FA | 0.109977 |
| rh_parstriangularis | FA | 0.109801 |
| lh_superiorfrontal | QIV | 0.109545 |
| lh_posteriorcingulate | FA | 0.109116 |
| Right_Pallidum | FA | 0.108278 |

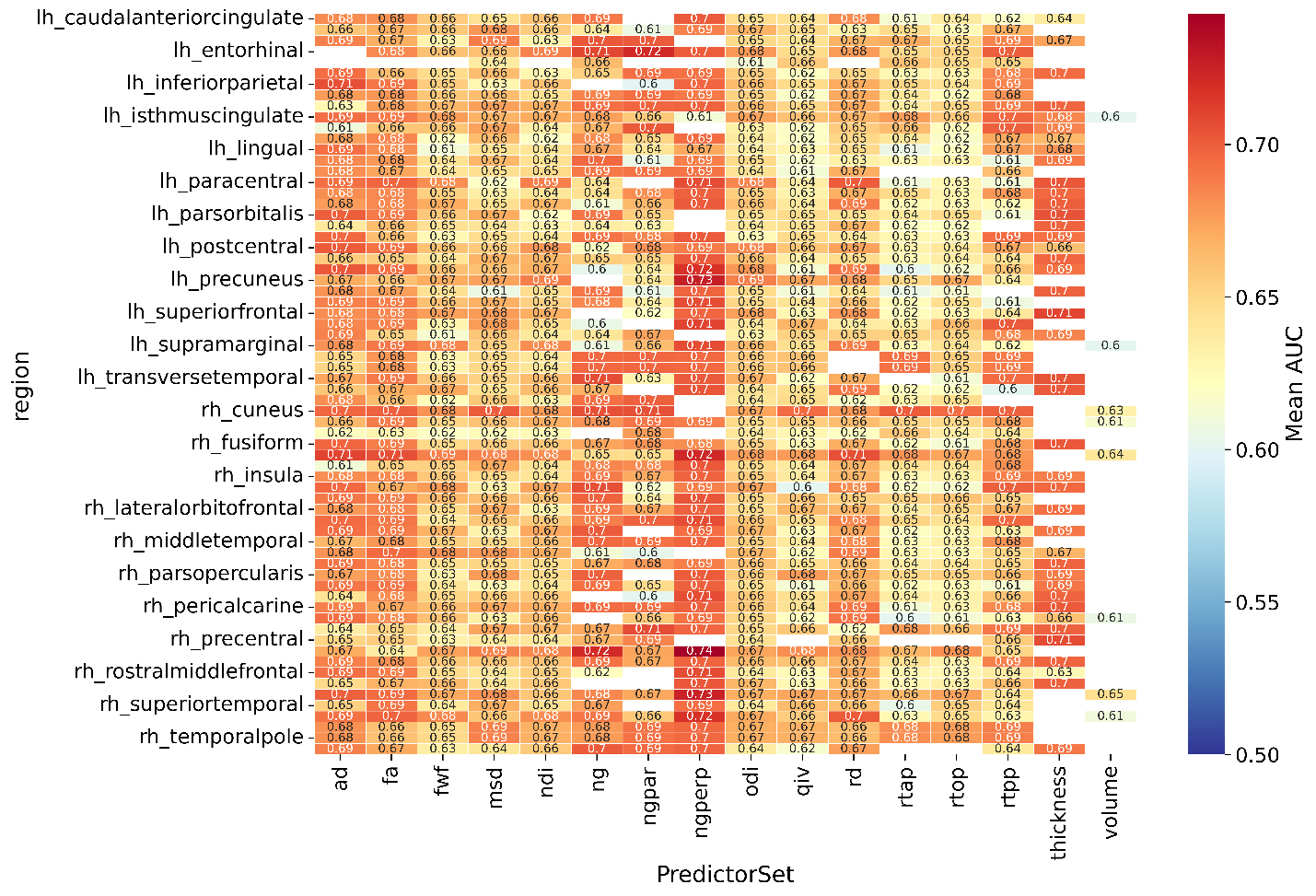

Supp. Fig. 1

Average AUC across regions for models where a particular predictor is the strongest weight in the model. Perpendicular NG and cortical thickness have substantially higher AUCs than other predictors. Only regions with an average AUC >0.5 for a given predictor shown.

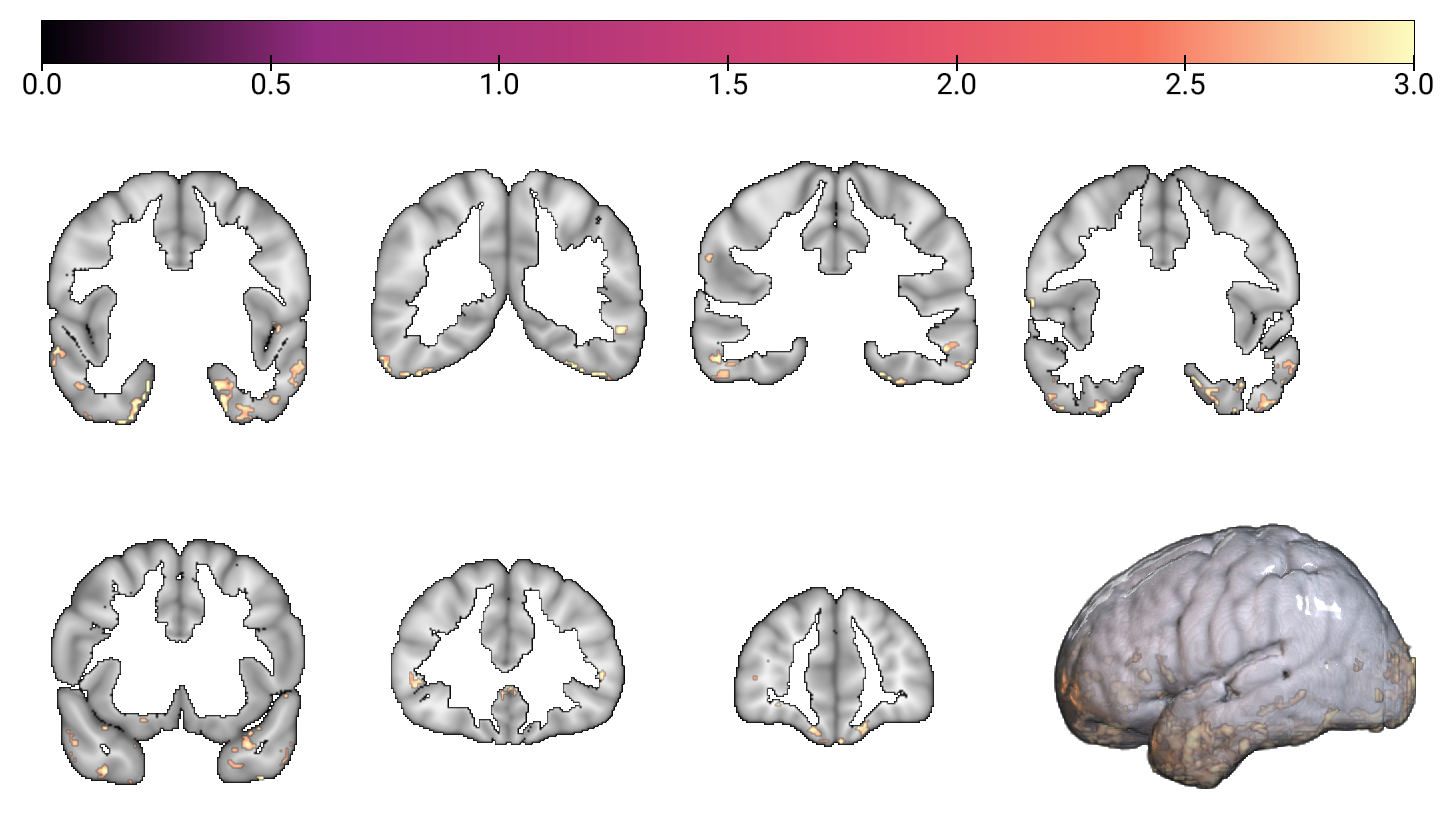

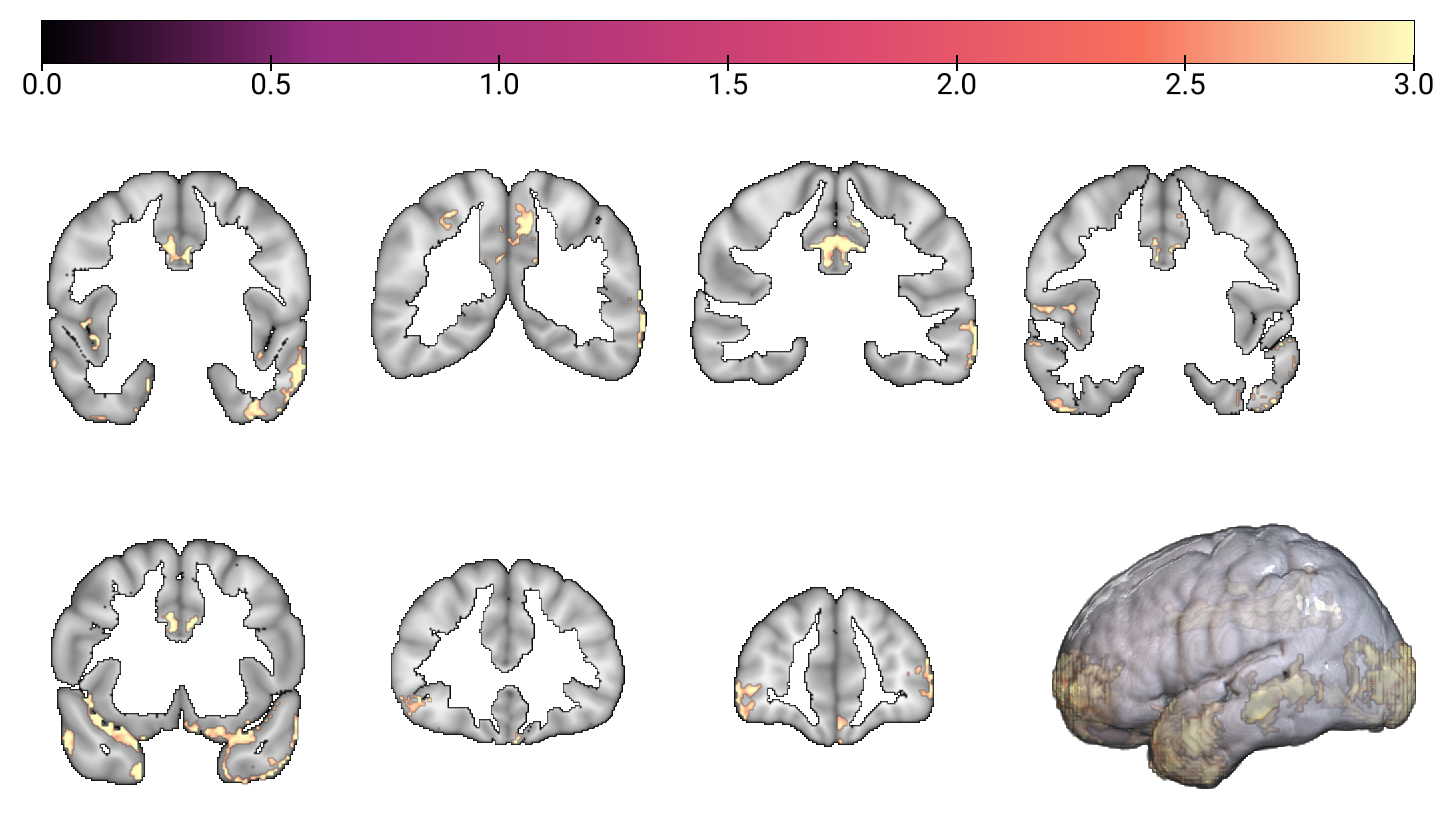

Supp. Fig 2. A) Voxel-wise prediction of tau positivity highlighted regions in the inferior temporal lobe. Color bar corresponds to z-score, where a higher absolute value of a z-score means the voxel contributed more to the tau positivity status decision; voxels restricted to clusters larger than 61 voxels and values of |z| > 2.58. B) When restricting the voxel-wise framework to only amyloid beta positive individuals, signal increased in the temporal lobe, as well as in the precuneus and posterior cingulate region.
